# Structural snapshots of the CFTR gating cycle under active ATP turnover

**DOI:** 10.64898/2026.12.04.771476

**Authors:** Paul G. Young, Jue Chen

## Abstract

The cystic fibrosis transmembrane conductance regulator (CFTR) is an atypical ATP-binding cassette (ABC) transporter that functions as a phosphorylation-regulated, ATP-gated chloride channel. Although ATP binding and hydrolysis are known to drive gating, the structural intermediates linking nucleotide turnover to pore opening and closure have remained undefined, in part because prior structures relied on a hydrolysis-deficient mutant and captured only endpoints of the cycle. Here, we determined cryo-EM structures of wild-type CFTR under active ATP-turnover conditions, resolving five conformations from a single dataset. Three contain a closed NBD dimer: a previously unobserved, pore-closed C_2_ intermediate predicted by single-molecule FRET studies; the pre-hydrolytic, pore-open O_1_ state; and the long-sought post-hydrolytic, pore-open O_2_ state. The remaining structures capture the NBDs fully separated and density resolving how the R domain engages the NBDs and pore to maintain autoinhibition. Comparison across these states reveals that ATP turnover does not simply switch the NBDs between associated and dissociated states; instead, it drives asymmetric rearrangements within the NBD dimer, most notably a pronounced conformational change at the catalytically inactive degenerate site that had been presumed static. Together, these structures clarify how ATP binding, hydrolysis, and NBD remodeling are transmitted to the transmembrane domains to control pore gating.

## INTRODUCTION

The cystic fibrosis transmembrane conductance regulator (CFTR) is a member of the ATP-binding cassette (ABC) transporter superfamily that functions as an ATP-gated anion channel (Gadsby et al., 2006). Unlike most ABC transporters, which use the energy of ATP hydrolysis to drive substrate translocation across membranes, CFTR couples ATP binding and hydrolysis to gate a chloride-permeable pore. Mutations that disrupt CFTR expression, structure, or function cause cystic fibrosis, making the molecular mechanism of CFTR gating a longstanding focus of structural and functional investigation.

CFTR comprises two homologous transmembrane domains (TMDs), two nucleotide-binding domains (NBD1 and NBD2), and a unique regulatory (R) domain containing more than 10 phosphorylation sites. The NBDs are functionally asymmetric and form two composite ATP-binding sites with distinct roles: the consensus site is catalytically active, whereas the degenerate site retains ATP but has little or no hydrolytic activity (Aleksandrov et al., 2002; Basso et al., 2003; Berger et al., 2005; Tsai et al., 2010). Electrophysiological studies have established a general framework for the CFTR gating cycle. The dephosphorylated R domain inhibits channel activity, whereas phosphorylation by protein kinase A (PKA) enables ATP-dependent gating, with ATP binding promoting pore opening and hydrolysis at the consensus site promoting pore closure (Carson et al., 1995; Zhou et al., 2006). Cryo-EM structures have captured NBD-separated, pore-closed conformations and tightly NBD-dimerized, pore-open conformations, revealing large-scale movements of the NBDs and TMDs as well as local rearrangements of pore-lining helices during gating (Liu et al., 2017; Zhang et al., 2018, 2017; Zhang and Chen, 2016). However, available pore-open structures were obtained using the ATP hydrolysis-deficient E1371Q variant to stabilize a pre-hydrolytic state. Consequently, structural studies have largely captured endpoints of the gating cycle, leaving the intermediate states that connect NBD movements to pore gating undefined.

Recent single-molecule FRET (smFRET) studies have challenged the view that NBD dimerization and pore opening are tightly coupled. Under saturating ATP conditions, phosphorylated CFTR spends most of its time in a high-FRET, NBD-dimerized conformation, whereas the pore is open only a fraction of the time (Levring et al., 2023). Kinetic measurements further showed that NBD dimerization precedes pore opening and can persist through successive gating cycles, corroborating electrophysiological findings (Sorum et al., 2015; Tsai et al., 2010). These observations imply a non-conductive, NBD-associated intermediate that precedes pore opening. In parallel, single-channel studies have long supported two distinct open states, in which ATP hydrolysis promotes a transition from the initial O_2_ state to a second _2_ state, rather than immediate pore closure (Gunderson and Kopito, 1995; Ishihara and Welsh, 1997). Although both states have been inferred functionally, the molecular basis of the post-hydrolytic _2_ state and the structural intermediate preceding pore opening have remained elusive.

Here, we determined cryo-EM structures of WT CFTR under active ATP-turnover conditions, capturing five distinct conformations from a single dataset. These include three NBD-associated states—a previously unobserved NBD-associated, pore-closed C state, the pre-hydrolytic open _2_ state, and the previously elusive post-hydrolytic open _2_ state—as well as two NBD-separated conformations that reveal new details of R domain autoinhibition. Together, these structures reveal the conformational transitions that couple ATP binding and hydrolysis to CFTR gating.

## RESULTS

### The spectrum of CFTR conformational states under active turnover

To define how conformational changes in the NBDs are coupled to pore gating, we determined structures of WT CFTR under active ATP-turnover conditions, generated by supplementing the cryo-EM sample with 10 mM ATP and an ATP-regeneration system. From this dataset, we resolved five distinct conformations, at nominal resolutions of 2.7–3.5 Å (Figure 1A-B; Figure S1). Nucleotide density was resolved at both binding sites, providing a basis for distinguishing their functional states (Figure 1A-B; Figure S2–S3).

**Figure 1.**
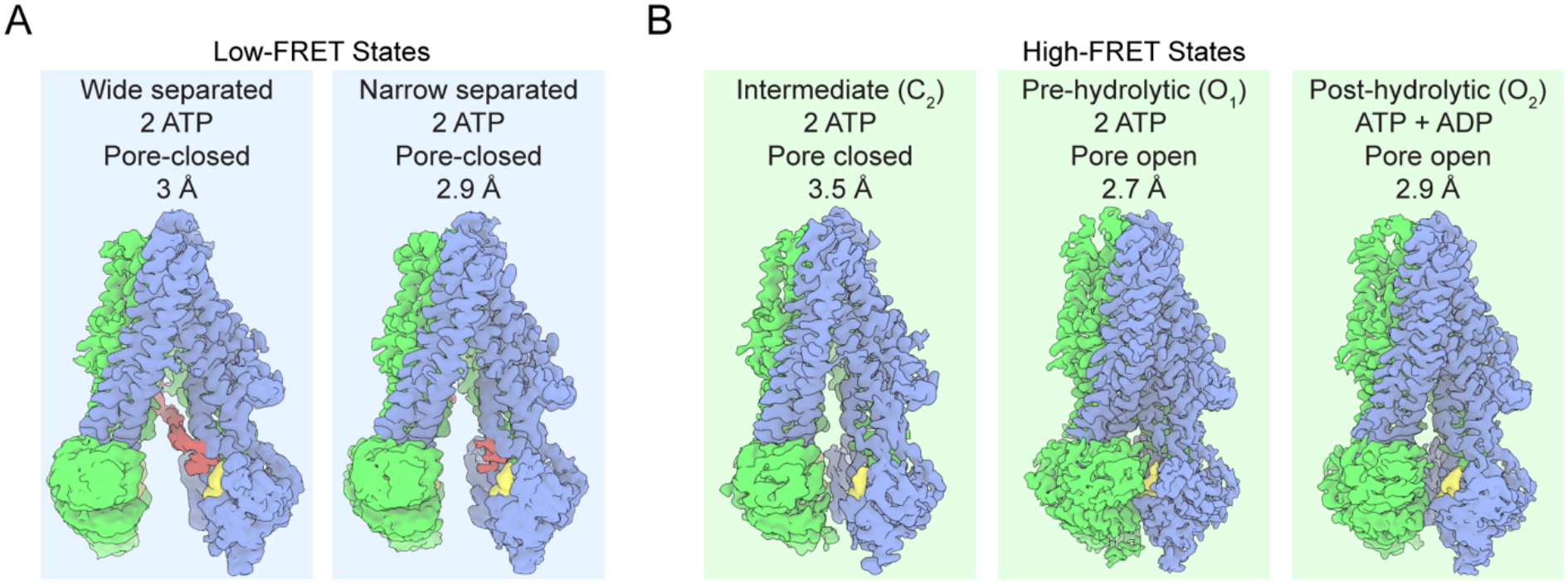
The conformational space of CFTR during gating. (**A**) Two NBD-separated structures corresponding to the low-FRET efficiencies observed in previous smFRET studies. Maps are displayed at a contour level of 0.0275. (**B**) Three NBD-dimerized conformations, corresponding to the high-FRET states. Maps are displayed at a contour level of 0.0482. Density for NBD1-TMD1 is shown in blue, NBD2-TMD2 in green, R domain in red, and ATP in yellow.

Two conformations exhibit completely separated NBDs despite ATP occupancy at both sites (Figure 1A; Figure S2A-B). The two differ primarily in the extent of NBD separation. Both structures contain R domain density within the intracellular opening, although substantially stronger density is observed in the more widely separated structure. Although the sample was treated with PKA, the phosphorylation status of the R domain cannot be established from the maps, these conformations cannot be assigned unambiguously to a particular phosphorylation state. Their similarity to previously observed dephosphorylated CFTR structures suggests that they represent states in which R domain-mediated inhibition is maintained.

The remaining three classes exhibit contact between the two NBDs and reveal distinct relationships between NBD association, nucleotide state, and pore conformation. One structure exhibits a partially closed NBD interface and a closed pore, with ATP density at both binding sites (Figure 1B; Figure S3A). We designate this previously unobserved conformation C_2_, an NBD-associated, pore-closed state predicted by electrophysiological and smFRET studies (Levring et al., 2023; Szollosi et al., 2011; Tsai et al., 2010, 2009). A second structure exhibits a tightly dimerized NBD interface, ATP at both sites, and an open pore, and is essentially indistinguishable from previously reported structures of the hydrolysis-deficient E1371Q variant (Fiedorczuk and Chen, 2022; Zhang et al., 2018). We therefore designate this conformation O_2_, the pre-hydrolytic open state (Figure 1B; Figure S3B). The third structure exhibits a “cracked-open” NBD dimer, with clear ADP at the consensus site and an open pore, identifying it as the previously elusive post-hydrolytic O_2_ state (Figure 1B; Figure S3C).

Together, these structures capture the major conformational states of WT CFTR under active ATP turnover, including the C_2_ and O_2_ states previously inferred from functional measurements but not structurally observed, as well as the pre-hydrolytic O_2_ state and two distinct NBD-separated conformations. They provide a structural framework for understanding how ATP binding, NBD association, ATP hydrolysis, and pore gating are coupled.

### The C_2_ state: an NBD-dimerized, channel-closed intermediate

Recent smFRET studies show that under saturating ATP conditions, nearly 85% of phosphorylated CFTR adopts the high-FRET, NBD-dimerized conformation, whereas the channel open probability is only ∼22%, indicating that most NBD-dimerized channels are non-conductive. Furthermore, upon ATP binding, NBD dimerization precedes pore opening by ∼0.5 second and persists through successive rounds of channel gating (Levring et al., 2023; Tsai et al., 2010). Together, these observations predict an intermediate in which the pore is closed while the NBDs remain associated, but no such structure has been resolved. By determining structures under active turnover conditions, we have captured this predicted intermediate, in which the NBDs are in contact while the extracellular exit of the pore is closed (Figure 2).

**Figure 2.**
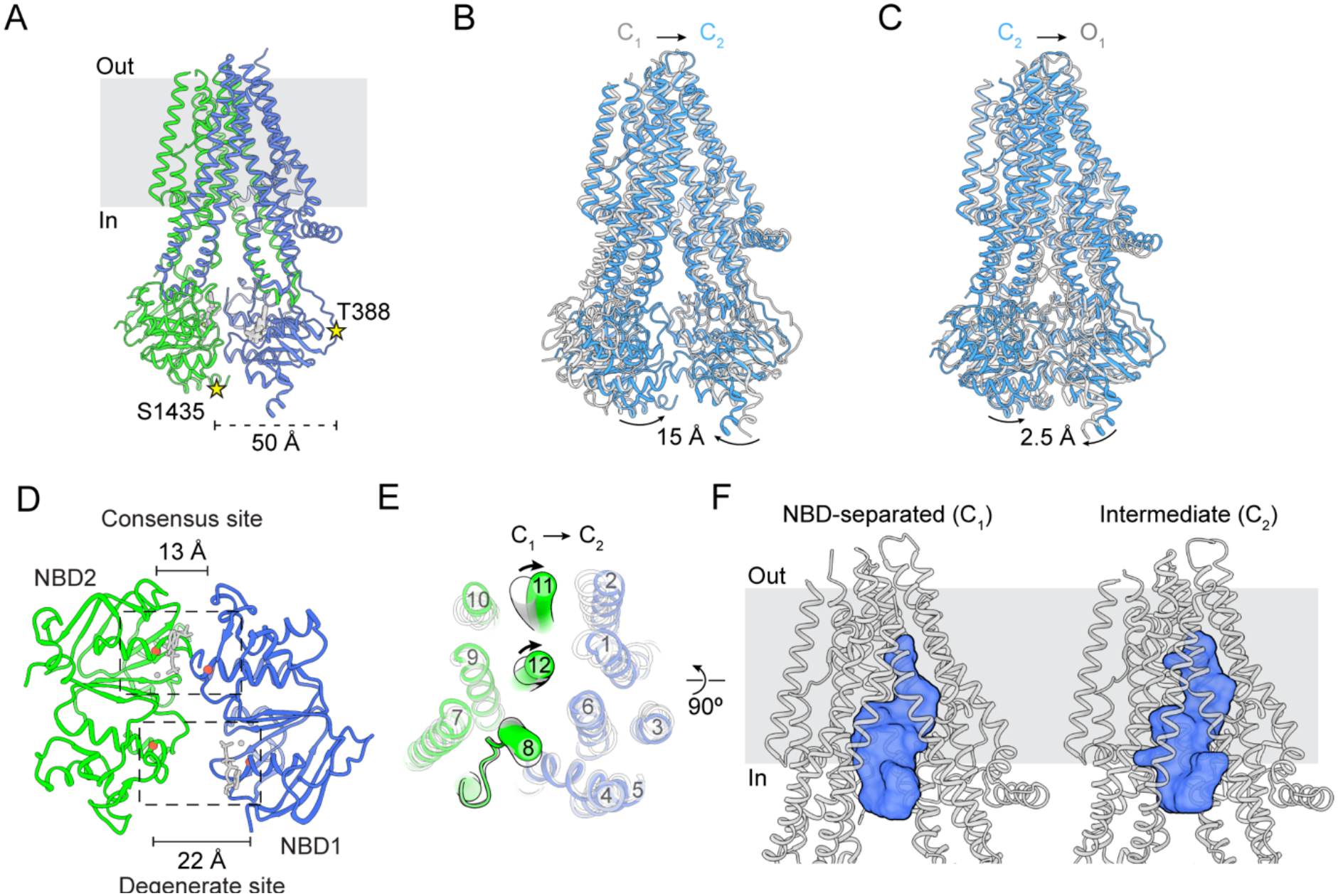
The structure of an NBD-dimerized, channel-closed C_2_ intermediate. (**A**) Overall structure. NBD1-TMD1 is colored blue, NBD2-TMD2 is colored green, and ATP is colored silver. FRET labelling sites used in Levring *et al*., 2023, S1435 and T388, are denoted by stars. The 50 Å inter-FRET pair distance, measured between the respective C_α_ atoms, is indicated. (**B)**, (**C**) Superposition of the NBD-dimerized, pore-closed C_2_ state (blue) with either the NBD-separated, pore-closed C_1_ (**B**) or NBD-dimerized, pore-open O_1_ (**C**) state shown in gray. Distances reflect the difference in NBD separation between the two conformations in each panel as measured between the NBD1 C-terminal residue T629 and NBD2 C-terminal residue D1425. (**D**) The two composite ATP-binding sites as viewed from the pore. Inter-NBD distance at each site was measured between the C_α_ atoms of the Walker A lysine and invariant signature motif glycine (orange). (**E**) Superposition of the transmembrane helices of the C_1_ (gray) and C_2_ (colored) states as viewed from the extracellular space generated by local superposition of NBD2-TMD2. (**F**) Pore profiles (blue) of the C_1_ and C_2_ structures as defined by HOLE analysis with a probe the size of a dehydrated chloride ion (radius 1.7 Å).

The overall conformation of this structure falls between the two previously reported structures (Figure 2B-C). Compared with the NBD-separated state, both the TM bundles and the NBDs have moved closer together, narrowing the intracellular opening as if a pair of tweezers were closing inward (Figure 2B). However, the extent of NBD closure is incomplete and does not reach that observed in the pre-hydrolytic, NBD-dimerized conformation (Figure 2C). The two ATP-binding sites adopt distinct conformations (Figure 2D). At the consensus site, ATP is bound at the dimer interface, which adopts a configuration that approaches its fully NBD-dimerized conformation (Figure 2D; Figure S3A). ATP is also bound at the degenerate site, but this interface remains incompletely formed, with the Walker A lysine positioned ∼9 Å farther from the glycine in the opposing signature motif than at the consensus site (Figure 2D).

This incomplete NBD dimerization is coupled to a distinct pore configuration (Figure 2E-F). The transition from the NBD-separated, pore-closed C_1_ state to the pore-open O_1_ conformation involves both rigid-body movements of the two NBD-TMD halves and local rearrangements of the extracellular segments of TM8 and TM12, which rotate by approximately 50° relative to their neighboring helices (Zhang et al., 2017). In the present intermediate state, the rigid-body movements have already occurred, albeit to a lesser extent than in the pore-open conformation (Figure 2B-C). However, local rearrangement of TM8 and TM12 has not yet taken place. The positions of TM8 and TM12 are nearly superimposable with those of the NBD-separated, pore-closed structure (Figure 2E). Consequently, the pore widens in the membrane center, but its extracellular exit remains closed (Figure 2F). Notably, the EM density for the extracellular ends of the pore-lining helices, including TM8 and TM12, is substantially weaker than that of the remaining transmembrane region, indicating increased conformational heterogeneity in these segments (Figure S3A), consistent with their local rearrangement accompanying pore opening.

Because the smFRET measurements report only the distance between T388 and S1435, they cannot distinguish a fully closed NBD dimer from one that has undergone localized rearrangements at the dimer interface. This intermediate structure resolves this ambiguity by revealing an NBD-dimerized conformation in which the interface is only partially closed, while the pore remains non-conductive. The ∼50-Å distance between the smFRET reporter positions, T388 and S1435 (Figure 2A), closely matches that expected for the high-FRET state, providing a structural basis for the NBD-dimerized, pore-closed intermediate inferred from smFRET studies. We designate this partially dimerized conformation the C_2_ state, distinguishing it from the NBD-separated closed state, designated C_2_. Together, these structural and functional observations identify C_2_ as an intermediate formed after ATP binding but before pore opening.

### The O_2_ state: pre-hydrolytic, channel-open conformation

We next asked whether the open conformation captured with the E1371Q variant recapitulates the pre-hydrolytic O_1_ state of WT CFTR. Indeed, WT CFTR adopts a pre-hydrolytic conformation that is essentially indistinguishable from the E1371Q structures. Only minor differences in side-chain conformations were observed near position 1371, the substituted site (RMSD 0.604 Å across 1173 C_α_ atoms; Figure 3A; Figure S4A).

**Figure 3.**
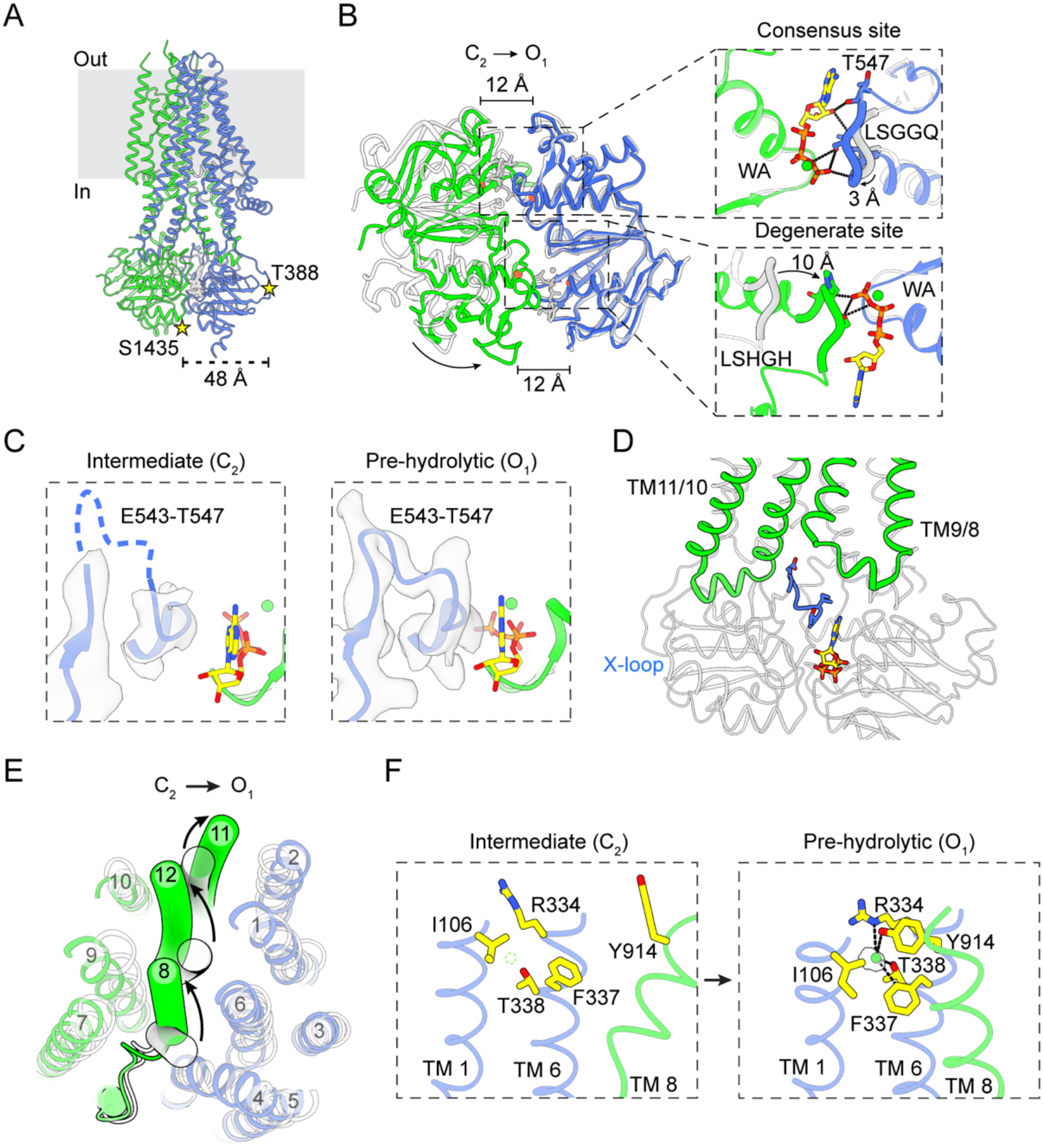
The pre-hydrolytic, channel-open O_1_ state. **(A)** Overall structure. Inter-FRET pair distance (48 Å) is measured as in Figure 2A. **(B)** Conformational changes in the NBDs accompanying transition from C_2_ (gray) to the pre-hydrolytic O_1_ (colored) state. Inter-NBD distances were measured as in Figure 2D. (*Left*) Global superposition, based on alignment of NBD1-TMD1. (*Right*) Local changes at the consensus (*top*) and degenerate (*bottom*) sites, based on alignment of the catalytic subdomain of each NBD (residues 391-471 for NBD1 and 1203-1283 for NBD2). Dotted lines indicate H-bonds. The distance moved by the signature sequences (LSGGQ or LSHGH) towards the Walker A (WA) motifs was measured between G550 at the consensus site and G1349 at the degenerate site. **(C)** Cryo-EM density corresponding to residues E543-T547 appears with transition to the O_1_ state. Protein structure is shown as cartoon where resolved. Where unresolved, structure is shown as dotted line. Cryo-EM density for the NBD1 X-loop and signature sequence is shown in silver at a contour level of 0.06. **(D)** The X-loop (blue) contacts CHs from both TMDs in the O_1_ state. **(E)** Conformational changes of the pore-lining helices. Superposition of the C_2_ (gray) and O_1_ (colored) states as viewed from the extracellular space, generated by local superposition of NBD2-TMD2. In the transition to the open-pore conformation, TM8 undergoes a 40° rotation, TM12 a 20° rotation, and TM11 a 10° rotation. **(F)** Zoom-in view of the selectivity filter in the C_2_ (*Left*) and O_1_ (*Right*) states. Residues forming the selectivity filter are shown as sticks. In the O_1_ state, a bound chloride ion is shown as a green sphere surrounded by cryo-EM density in silver. Density is shown at a contour level of 0.045.

Comparison with the preceding C_2_ state reveals how completion of the NBD dimer interface is coupled to pore opening. At both ATP-binding sites, the signature motifs move toward the bound ATP, completing the tightly packed interface competent for hydrolysis (Figure 3B). Consistent with this structural transition, double-mutant cycle analysis (Vergani et al., 2005) identified an energetically coupled interaction between R555 in NBD1 and T1246 in NBD2 that strengthens as the channel approaches the open state. These residues are separated by ∼6 Å in C_2_, too far for hydrogen bond formation, but form a hydrogen bond in O_2_ (Figure S4B). In addition, residues 543–547 immediately preceding the NBD1 signature motif become ordered (Figure 3C). This segment, known as the X-loop, has been implicated in NBD-TMD coupling in ABC transporters (Dawson and Locher, 2006; Strickland et al., 2019; Szöllősi et al., 2018). In the O_2_ structure, the X-loop contacts the bound ATP and extends into the NBD-TMD interface, where it interacts with cytoplasmic coupling helices from both TMDs (Figure 3D). Thus, ordering of the X-loop could promote the TMD rearrangements required for transition from the closed C_2_ pore to the open O_2_ pore.

Formation of the tight NBD dimer is accompanied by further rigid-body movement of the two TMDs toward each other and local rearrangements of TM8, TM11, and TM12 that convert the closed C_2_ pore into the open O_2_ pore (Figure 3E). These coordinated movements dilate the extracellular portion of the pore and establish the chloride selectivity filter, as evidenced by density for a chloride ion coordinated by R334, F337, T338, and Y914 (Figure 3F), as observed in previous E1371Q structures (Levring and Chen, 2024). The resulting O_2_ conformation thus represents the fully engaged, pre-hydrolytic state, in which the pore is open and ATP is poised for hydrolysis.

### The O_2_ state: the post-hydrolytic, channel-open conformation

Single-channel analysis indicates that ATP hydrolysis does not immediately close the pore; instead, it drives a transition from the O_1_ to the O_2_ state, which is characterized by different pore properties (Gunderson and Kopito, 1995; Ishihara and Welsh, 1997; Jih et al., 2012; Zhang and Hwang, 2017).

We have now determined the structure of the O_2_ state, revealing the molecular details of this post-hydrolytic rearrangement (Figure 4).

**Figure 4.**
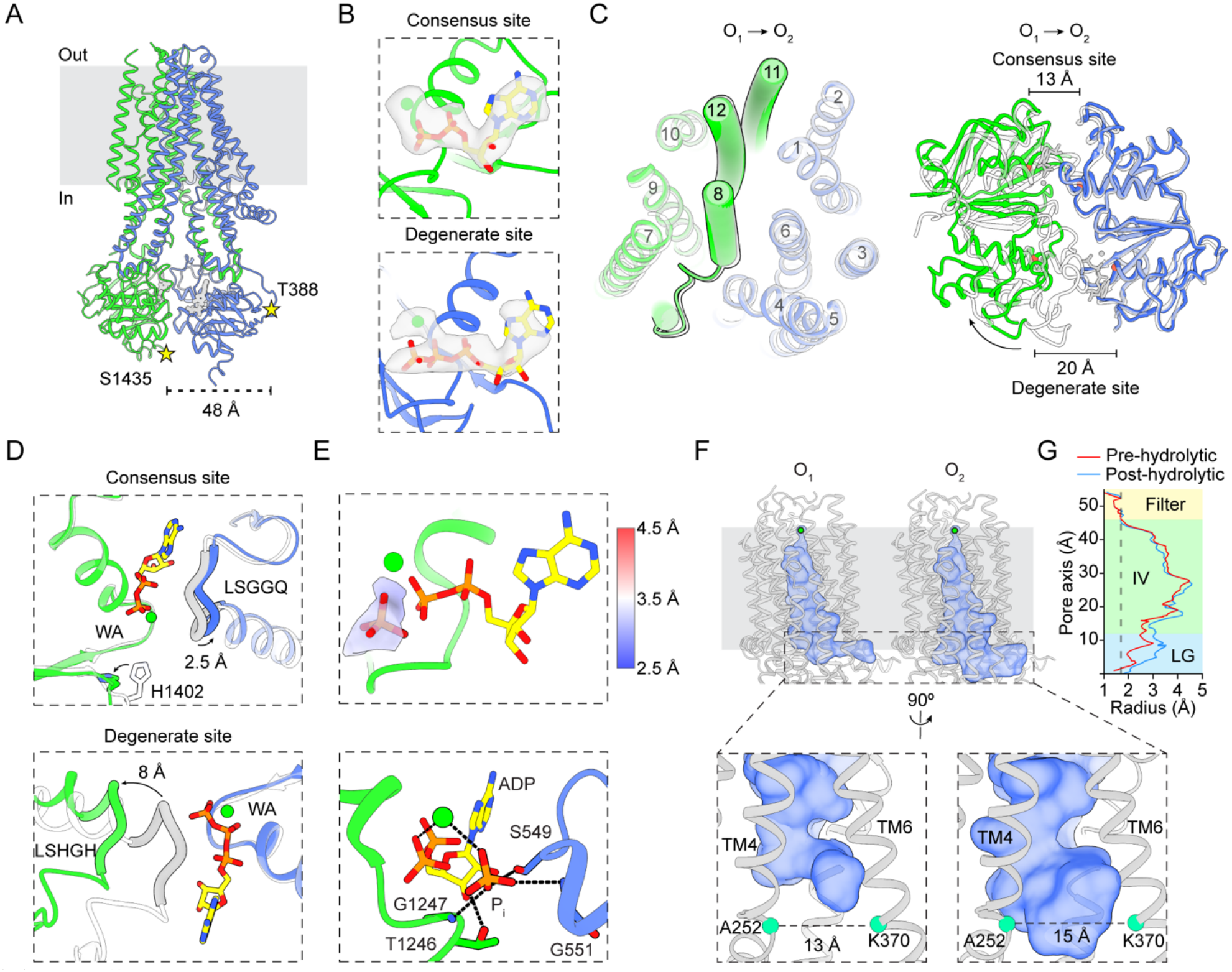
The structure of the post-hydrolytic, channel-open O_2_ conformation. **(A)** Overall structure. **(B)** Nucleotide density, contoured to 0.07, at the consensus site (*top*) and degenerate site (*bottom*). **(C)** (*Left*) Superposition of the transmembrane helices of the O_1_ (gray) and O_2_ (colored) states, generated by superposition of NBD2-TMD2. (*Right*) Superposition of the NBDs, generated by alignment of NBD2-TMD2. Inter-NBD distance at each site was measured between the Cα atoms of the Walker A lysine and invariant signature motif glycine (orange). **(D)** Local changes at the ATP-binding sites between the O_1_ (gray) and O_2_ (colored) states. Superposition of each composite site generated by local superposition of the catalytic subdomain of each NBD (residues 391-471 for NBD1 and 1203-1283 for NBD2). Dotted lines indicate H-bonds. The distance moved by the signature sequences (LSGGQ or LSHGH) towards the Walker A (WA) motifs was measured between G550 at the consensus site and G1349 at the degenerate site. **(E)** (*Top*) Local resolution of extra density at the consensus site in the O_2_ state. Density is shown at a contour of 0.055. P_i_ is modeled into the density. (*Bottom*) Potential interactions between putative P_i_ modeled into the extra density. Interactions (H-bonds and P_i_-Mg^2+^ coordination) are shown as black dashed lines. **(F)** (*Top*) Side-by-side comparison of the pore in the O_1_ (*left*) and O_2_ (*right*) states. Pore dimensions were mapped by HOLE using a probe the size of a dehydrated chloride ion (1.7 Å) and shown as a blue surface. The selectivity filter in each structure is denoted by a chloride ion depicted as a green sphere. (*Bottom*) Comparison of the lateral gate between TMs 4 and 6 in the O_1_ (*left*) and O_2_ (*right*) states. The path accessible to a probe the size of a dehydrated chloride ion is shown as a blue surface. Distance between TMs 4 and 6 as measured by the distance between the C_α_ atoms of A252 and K370. **(G)** Pore radius along the pore axis in the pre-hydrolytic (O_1_) and post-hydrolytic (O_2_) states. A profile was generated in HOLE using a probe of radius 1.4 Å to ensure sampling of the pore’s full extent. The radius at each *z* level of the profile was then plotted as a function of its length along the pore. The dotted line indicates the radius of a dehydrated chloride ion (1.7 Å). The lateral gate (LG), defined as the start of the HOLE profile at its lower boundary and the C_α_ of K190 at its upper boundary, is colored in blue. The internal vestibule (IV), defined as the C_α_ of K190 at its lower boundary and the C_α_ of S341 at its upper boundary, is colored green. The narrow region of the pore (Filter), defined as the C_α_ of S341 at its lower boundary and the pore exit (at the level of the C_α_ of R334), is colored yellow.

In this conformation the pore remains open, while the density at the consensus site is consistent with ADP rather than ATP (Figure 4A-C). Compared with the O_1_ state, the NBD dimer loosens at both sites, but unexpectedly the separation is more pronounced at the degenerate site (Figure 4C-D). At the consensus site, loss of the γ-phosphate eliminates its extensive interactions with the NBD1 signature motif, resulting in a 2.5-Å displacement of the LSGGQ sequence relative to its position in the O_1_ state (Figure 4D). This movement is transmitted to the X-loop immediately upstream, widening the consensus site portal sufficiently for nucleotide exchange, consistent with prior estimates (Chaves and Gadsby, 2015) (Figure S5A). In addition, the conserved histidine H1402 rotates away from the nucleotide, as it no longer coordinates the γ-phosphate. Intriguingly, we observe a small, discrete density adjacent to ADP, positioned ∼1.7 Å from the corresponding γ-phosphate in the pre-hydrolytic O_2_ state (Figure 4E). Although its identity cannot be established definitively, this density may correspond to inorganic phosphate (P_i_) retained after hydrolysis. Modeling P_i_ at this position is chemically plausible, as it can be coordinated by Mg²_2_, S549, T1246, and two backbone N atoms (Figure 4E).

In contrast to the modest rearrangement at the consensus site, the degenerate site undergoes a substantially greater conformational change (Figure 4C-D). ATP remains bound at the Walker A motif of NBD1, but the NBD2 signature motif shifts ∼8 Å away, disrupting its interactions with the bound nucleotide and markedly weakening the NBD interface. The well-resolved ATP density is consistent with previous studies showing that ATP is retained at the degenerate site over multiple gating cycles (Figure 4B) (Aleksandrov et al., 2002; Basso et al., 2003; Tsai et al., 2010).

The conformational rearrangement of the NBDs is transmitted into the pore, with its structural impact progressively diminishing from the cytosolic toward the extracellular face. The intracellular lateral opening, formed by TM4 and TM6, undergoes a dilation of ∼2 Å, as measured between the C_α_ atoms of A252 on TM4 and K370 on TM6, accompanied by a modest expansion of the intracellular vestibule (Figure 4F-G). In contrast, the extracellular gate and selectivity filter remain essentially unchanged between the pre- and post-hydrolytic states, and clear density for a bound chloride ion retained in the filter is present in the same position as in the O_1_ state (Figure S5B).

These findings suggest that ATP hydrolysis drives an asymmetric rearrangement of the NBD interface that is coupled to the cytosolic portion of the pore, while leaving the extracellular gate largely unchanged. Thus, the energy released by hydrolysis is not immediately used to close the pore but is instead redistributed through the NBD and TMD interfaces.

### A conserved negatively charged segment stabilizes R domain insertion

Thus far, we have described the C_2_, O_1_, and O_2_ states, in which the NBDs remain in close proximity. From the same dataset, we also resolved two conformations in which the NBDs are completely separated (Figure 1A). One closely resembles the previously determined dephosphorylated structure (Liu et al., 2017), whereas the other exhibits an additional ∼3 Å separation between the NBDs (Figure 5; Figure S2A–B; Figure S6A). In both structures, ATP is bound to the NBDs, and R domain density is visible within the intracellular opening between the two halves of the channel. These conformations could represent unphosphorylated or partially phosphorylated CFTR, or the ∼15% of phosphorylated CFTR molecules that remain NBD-separated under saturating ATP conditions according to smFRET measurements (Levring et al., 2023). We cannot distinguish among these possibilities because none of the R domain phosphorylation sites is sufficiently resolved to establish its phosphorylation state.

**Figure 5.**
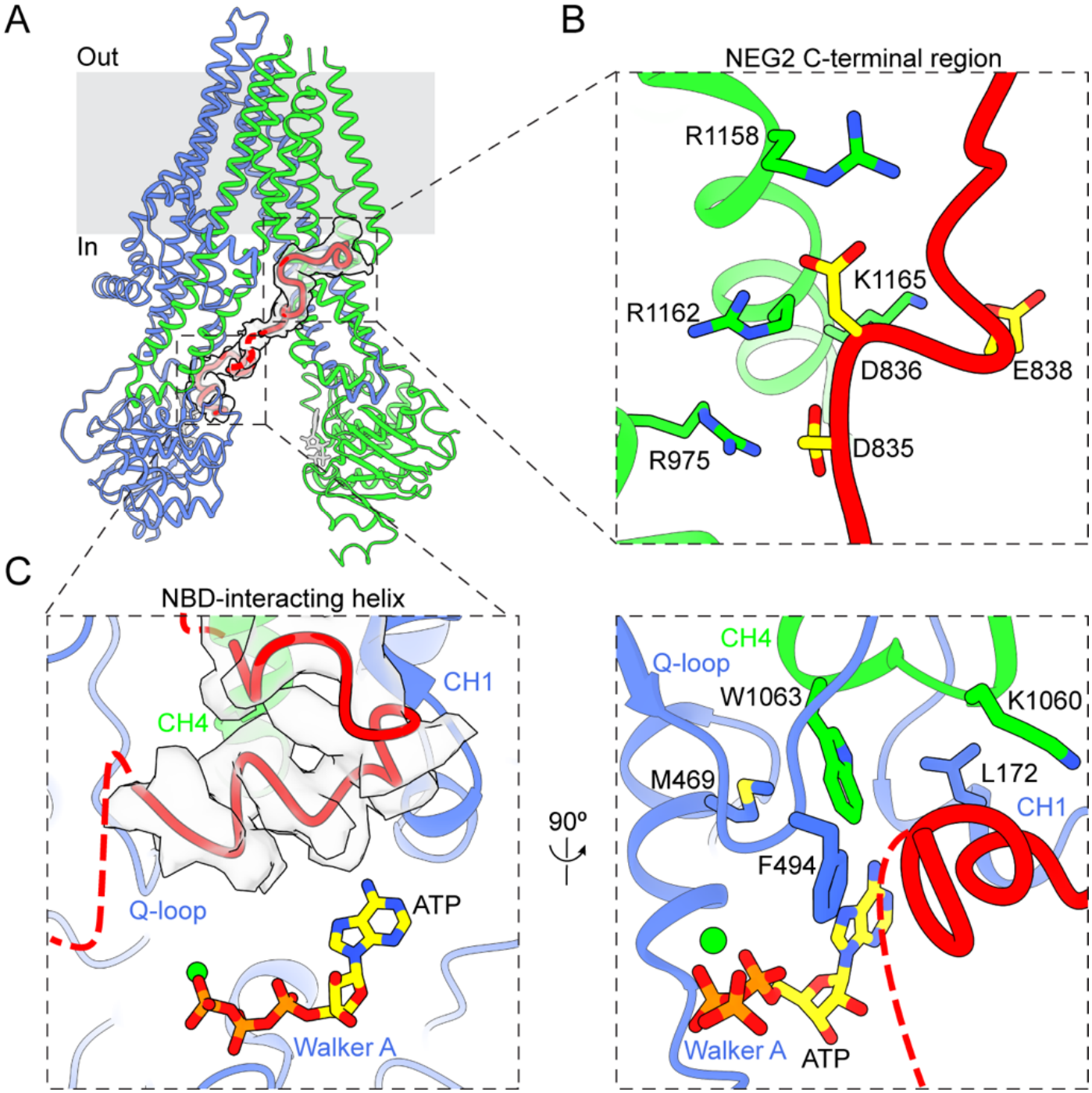
The NBD widely-separated structure. **(A)** Structure of the wide NBD-separated model, with NBD1-TMD1 colored blue, NBD2-TMD2 colored green, the R domain colored red, and ATP colored silver. Cryo-EM density for the R domain is shown in silver at a contour level of 0.03. **(B)** Zoom-in view of the NEG2 C-terminal region and interacting residues from TMD2. **(C)** (*Left*) Backbone representation of the helical NBD1-interacting segment of the R domain colored red. Density corresponding to this segment is shown in silver at a contour level of 0.04. (*Right*) ATP and residues from CH1, CH4, the NBD1 Q-loop, and NBD1 Walker A that interact with the R domain helical segment are shown as sticks.

In the more widely separated NBD structure, additional R domain density revealed features that have not been observed previously (Figure 5). This density showed clear continuity with the lasso helix of TMD2, enabling us to assign residues 835–842 of the R domain (Figure S6B). The newly resolved segment encompasses the C-terminal portion of the negatively charged NEG2 region (residues 817–838), which has been implicated in CFTR gating (Wang and Duan, 2012; Xie et al., 2002). Mutations of D835, D836, and E838 alter PKA-dependent channel activation, although these effects were previously attributed to a putative electrostatic interaction with cytoplasmic loop 3 (Wang and Duan, 2012). Here, we find that D835, D836, and E838 form electrostatic interactions with a positively charged surface spanning TM10 and TM12, involving R975 of TM10 and R1158, R1162, and K1165 of TM12 (Figure 5B). All residues contributing to this electrostatic interface are well-conserved (Figure S6C), and substitutions of R1158 reduced PKA dependence (Castanier et al., 2024), as did substitutions of D835, D836, and E838 or deletion of D836 (Csanády et al., 2000; Wang and Duan, 2012). Additionally, covalent modification of C832 directly adjacent to this segment was found to stimulate channel activity (Cotten and Welsh, 1997). By resolving this interface, our structure therefore explains the importance of these residues in anchoring the R domain in its autoinhibitory position.

In addition, our maps reveal a short helical segment of the R domain at the degenerate site (Figure 5C; Figure S6D). Amorphous density in this region was also observed in previous structures of dephosphorylated CFTR (Fiedorczuk and Chen, 2022; Levring et al., 2023; Liu et al., 2017), albeit with lower definition (Figure S6D). While its sequence cannot be assigned with confidence, this helix is positioned to simultaneously contact several key elements in coupling ATP hydrolysis to gating, including F494 of the NBD1 Q-loop, M469 of the Walker A motif, L172 of the coupling helix (CH) 1, W1063 and K1060 of CH4, and the adenosine base of ATP (Figure 5C). The direct R domain/ATP contact is reminiscent of autoinhibited MRP2, in which basic residues in the R domain coordinate the bound ATP and suppress basal ATPase activity (Koide et al., 2025; Mazza et al., 2024). Thus, direct engagement of the ATP-binding site by the R domain may represent a conserved mechanism of ABC transporter autoinhibition.

## DISCUSSION

By determining structures of WT CFTR under active ATP-turnover conditions, we have captured the major structural states that populate the gating cycle and, importantly, visualized two conformations previously inferred from functional measurements but not observed structurally. The C_2_ state provides a structural basis for the NBD-associated, pore-closed intermediate predicted by smFRET, whereas the O_2_ structure reveals the architecture of the post-hydrolytic open state long inferred from single-channel measurements. The O_1_ structure, in turn, establishes that the pre-hydrolytic open conformation of WT CFTR is essentially identical to that stabilized by the hydrolysis-deficient E1371Q substitution. Together, these structures connect ATP binding and hydrolysis to NBD rearrangements and pore gating, thereby providing a structural framework for interpreting decades of functional studies.

Although the structures presented here are not an exhaustive catalog of CFTR conformations, they capture the major states sampled during gating. Together with previous biochemical, functional, and structural studies, they provide a more complete molecular framework for the conformational changes underlying CFTR function (Figure 6A-B). In the absence of phosphorylation, CFTR adopts an autoinhibited conformation in which the R domain sterically hinders NBD association (C_1_). Upon phosphorylation and in the presence of saturating ATP, the NBDs associate to form the C_2_ state, in which the NBD interface remains incompletely engaged. The TMDs move toward one another in C_2_, but TM8 and TM12 remain in a pore-closed configuration. Pore opening is accompanied by further tightening of the NBD interface and local rotation of TM8 and TM12, producing the O_1_ state. ATP hydrolysis causes asymmetric NBD dissociation and lateral gate expansion, resulting in a conductive O_2_ state. In most cycles, ADP release followed by ATP rebinding returns CFTR to C_2_. Less frequently, the NBDs fully dissociate, producing a conformation resembling C_1_ in which the R domain can re-engage the NBDs, particularly following dephosphorylation by cellular phosphatases. In this framework, the NBDs function not simply as a binary dimerization switch but as a dynamic mechanical interface whose local rearrangements regulate the probability of pore opening and closure.

**Figure 6.**
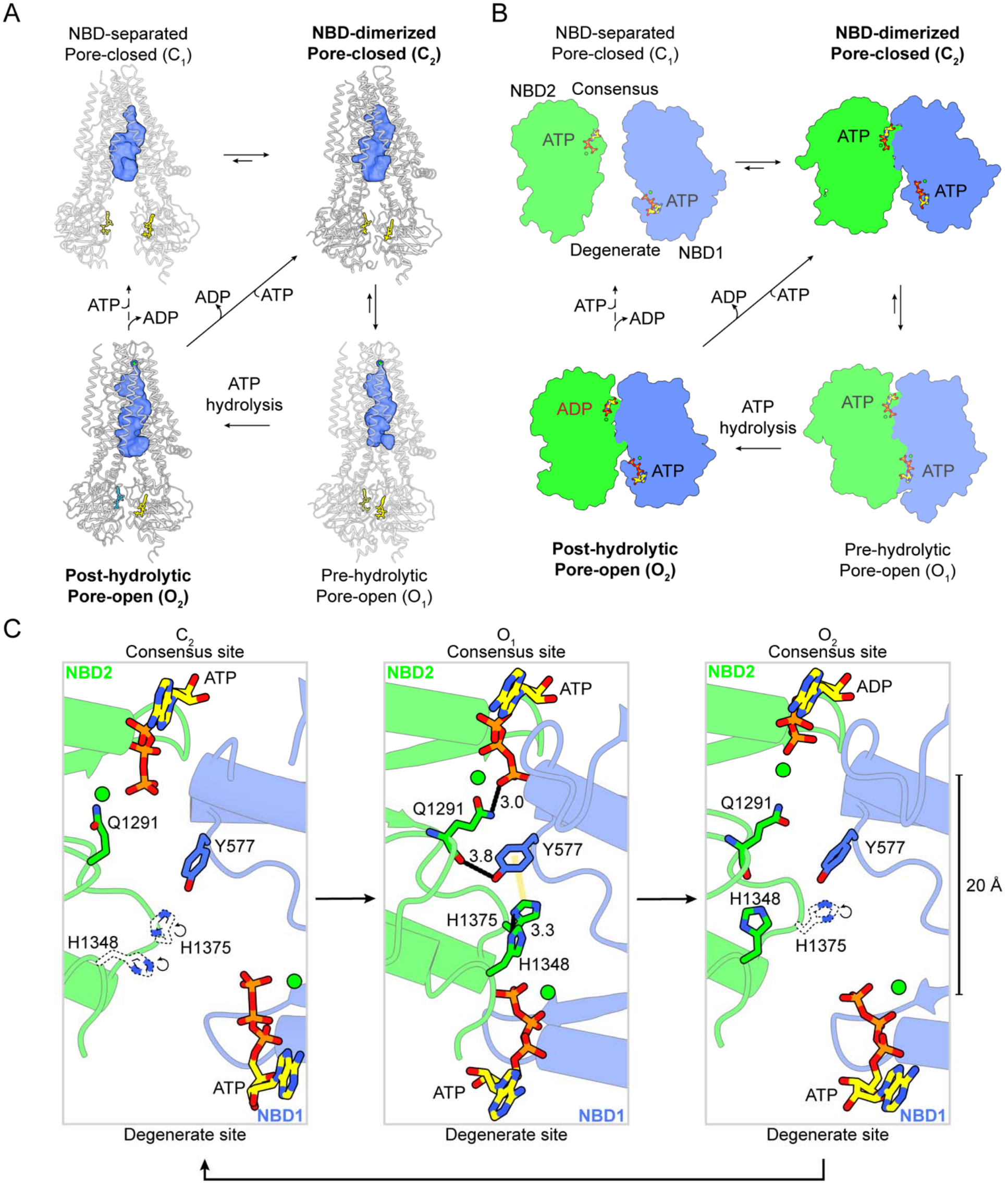
The CFTR gating cycle. **(A)** The major conformational states of CFTR and corresponding pore architectures at saturating ATP concentrations. **(B)** Schematic showing the conformational changes of the NBDs during a gating cycle. **(C)** ATP binding and hydrolysis at the consensus site modulates ordering of the degenerate site. Dimer interface as viewed from the pore. NBD1 is shown in blue, NBD2 in green, and ATP/ADP in yellow. Residues with unresolved side chains are shown in white with dotted outlines. H-bonds are shown as black dashed lines, and the Y577/H1375 T-shaped π-stack is shown as yellow dashes. The distance between the composite sites is noted, as measured by the distance between the γ-phosphates in the O_1_ state.

Relative to existing literature, an unexpected finding of this work is the asymmetry in conformational rearrangements at the two ATP-binding sites. CFTR is known to maintain an NBD-dimerized configuration across several gating cycles, leading to the hypothesis that this persistent association arises from stable contact at the degenerate site (Szollosi et al., 2011; Tsai et al., 2010). Here, we find that the degenerate site undergoes pronounced separation as CFTR progresses from O_2_ to O_2_ and subsequently to C_2_, despite ATP remaining bound throughout this sequence. In contrast, the consensus site undergoes comparatively modest rearrangements. Across all three states, the NBDs remain associated through stable engagement of the NBD1 D-loop with the NBD2 Walker A motif, which prevents complete NBD dissociation (Figure S4B).

This asymmetry arises from the distinct responses of the two NBDs to ATP hydrolysis. Transition from C_2_ to O_1_ repositions several residues at the consensus site, as well as Y577, H1348, and H1375, while inward rotation of the NBD2 helical subdomain brings the signature motif at the degenerate site into the closed dimer interface (Figure 6C; Figure S7A). Following hydrolysis, loss of the bridging γ-phosphate produces the opposite response: the γ-phosphate-sensing residues become more flexible, the NBD2 helical subdomain rotates outward, and H1348 and H1375 adopt alternative conformations that weaken NBD association at the degenerate site (Figure 6C; Figure S7A-B). In contrast, because ATP remains bound at the degenerate site, the NBD1 helical subdomain does not undergo a comparable rotation (Figure 6C; Figure S7C). Thus, ATP hydrolysis promotes an asymmetric “cracking” of the NBD dimer, with the dimer primarily maintained through interactions between the NBD1 D-loop and NBD2 Walker A. As CFTR is the only member of the ABCC family that harbors bulky aromatic residues in both its degenerate signature sequence and D-loops (Figure S7D), this asymmetric motion may be unique to CFTR.

More broadly, the structures determined in this study support a view of CFTR gating in which ATP turnover drives asymmetric, localized rearrangements within the NBD dimer, rather than a simple switch between associated and dissociated states. The molecular details of the conformational changes at the degenerate site reconcile earlier functional evidence that this site undergoes substantial rearrangement (Chaves and Gadsby, 2015; Csanády et al., 2013; Sorum et al., 2017, 2015), while retaining ATP and maintaining NBD association through successive rounds of gating (Aleksandrov et al., 2002; Basso et al., 2003; Levring et al., 2023; Tsai et al., 2010). These findings establish the degenerate site as a dynamic element that responds to the nucleotide state of the consensus site, providing a molecular framework for how ATP hydrolysis and rebinding are coupled to cycles of channel gating.

## MATERIALS AND METHODS

### Cell culture

*Spodoptera frugiperda* Sf9 cells (ATCC CRL-1711) were cultured in Sf-900 II SFM medium (Gibco) supplemented with 1% (v/v) antibiotic-antimycotic (Gibco) at 27°C. HEK293S GnTI^−^ cells (ATCC CRL-3022) were cultured in Freestyle 293 medium (Gibco) supplemented with 2% (v/v) FBS at 37°C with 8% CO_2_ and 80% humidity. All commercial cell lines were authenticated by their respective suppliers. Commercial cell lines were tested monthly for mycoplasma contamination by PCR using a Universal Mycoplasma Detection Kit (ATCC) and verified to be negative.

### Protein expression

WT CFTR was expressed and purified as previously described (Goehring et al., 2014; Liu et al., 2017). Briefly, bacmids encoding full-length, human CFTR fused to a C-terminal PreScission Protease-cleavable GFP tag were generated in DH10Bac *Escherichia coli* cells (Invitrogen). Recombinant baculovirus was produced and amplified in Sf9 cells. HEK293S GnTI^−^ suspension cells were grown at 37°C and infected with 10% (v/v) P4 baculovirus when they reached a density of 2.0-3.0 x 10^6^ cells/mL. After 12 h of infection, the temperature was reduced to 30°C, and protein expression was induced by addition of 10 mM (final concentration) sodium butyrate. Cells were grown at 30°C for an additional 48 h before harvesting by centrifugation.

### Protein purification

Human WT CFTR was purified as previously described (Liu et al., 2017). Cells were solubilized for 60 min at 4°C in extraction buffer containing 1.25% (w/v) 2,2-didecylpropane-1,3-bis-β-D-maltopyranoside (LMNG), 0.25% (w/v) cholesteryl hemisuccinate, 200 mM NaCl, 20 mM HEPES (pH 7.5 with NaOH), 2 mM MgCl_2_, 2 mM dithiothreitol (DTT), 20% (v/v) glycerol, 1 µg mL^−1^ pepstatin A, 1 µg mL^−1^ aprotinin, 100 µg mL^−1^ soy trypsin inhibitor, 1 mM benzamidine, 1 mM phenylmethylsulfonyl fluoride, and 3 µg mL^−1^ DNase I. Lysate was clarified by centrifugation at 75,000 x*g* for 40 min at 10°C, then flowed over NHS-activated Sepharose 4 Fast Flow resin (GE Healthcare) conjugated with GFP nanobody pre-equilibrated in extraction buffer that had been packed into a chromatography column. Flow-through lysate was collected and flowed over the resin two additional times. The resin was then washed with buffer containing 0.06% (w/v) digitonin, 200 mM NaCl, 20 mM HEPES (pH 7.5 with NaOH), and 2 mM MgCl_2_. The resin was then incubated for 1 h at 4°C with 0.35 mg mL^−1^ PreScission Protease to cleave off the GFP tag. PreScission Protease was removed by flowing eluate through Glutathione Sepharose 4B resin (Cytiva). The protein was then concentrated to a volume of ∼1 mL using a 15 mL Amicon spin concentrator with a 100-kDa molecular weight cutoff membrane (Millipore) and phosphorylated by 300 nM PKA for 1 h at room temperature. The sample was then purified by size-exclusion chromatography at 4°C using a Superose 6 10/300 GL column (GE Healthcare) equilibrated with buffer containing 0.03% (w/v) digitonin, 200 mM NaCl, 20 mM HEPES (pH 7.5 with NaOH), and 2 mM MgCl_2_. Peak fractions were pooled and concentrated using a 0.5 mL Amicon spin concentrator with a 100-kDa molecular weight cutoff membrane (Millipore) to a final concentration of 9 mg mL^−1^ (54 µM). Following concentration, an ATP regeneration system consisting of 0.01 mg mL^−1^ creatine phosphokinase (Sigma) and 1 mM creatine phosphate (Roche) was added directly to the sample.

### Cryo-EM grid preparation and data acquisition

Immediately before vitrification, 3 µL of sample was mixed with 1 µL 40 mM ATP/MgCl_2_ at room temperature for 15 s to initiate ATP turnover and give a final [CFTR] of 41 µM and final [ATP/Mg^2+^] of 10 mM. 3.5 µL of the mixture was then applied directly to glow-discharged Quantifoil R0.6/1 300 mesh Au grids with a wait time of 30 s. Grids were blotted for 3 s with a blot force of 0 and plunge frozen in liquid ethane using a Vitrobot Mark IV (Thermo Fisher Scientific) at 25°C and 100% humidity.

Cryo-EM data were collected using a 300-keV Titan Krios transmission electron microscope equipped with a cold-field emission gun and an energy filter (slit width 10 eV). A total of 26,035 micrographs were collected by a Falcon 4i camera with a physical pixel size of 0.743 Å and a target defocus value of −0.8 to −1.5 µm. The movies have 1170 internal frames and a total dose of 50 e^−^/Å^2^.

### Image processing

Image processing was performed in CryoSPARC v4, and the workflow is summarized in **Figures S1-S3** (Punjani et al., 2017). Images were gain-normalized and motion corrected using CryoSPARC’s Patch Motion Correction routine (Punjani et al., 2017). Contrast transfer function (CTF) parameters were estimated using the patch CTF estimation routines implemented in CryoSPARC. Initial particle picking was carried out with the Blob Picker job in CryoSPARC. Particles were extracted and subjected to multiple rounds of 2D classification, and remaining particles were used for *ab initio* reconstruction with 9 classes and a maximum alignment resolution of 8 Å. This yielded 4 “junk classes” (empty micelle or low-quality CFTR-containing reconstructions) and 5 “high-quality” reconstructions: NBD-widely-separated, NBD-narrowly-separated, a partial reconstruction lacking NBD1, TM10, and TM11, NBD-tightly-dimerized, and NBD-cracked. Although the partial reconstruction could arguably constitute a low-quality class, its component parts (TMD1 and NBD2-TMD2) were as well-resolved as those in the high-quality classes.

Each of the 5 high-quality classes was subjected to 3 iterative rounds of heterogeneous refinement using the output volumes from the *ab initio* job as bait. A representative sample of 5,000 particles was split from each of these 5 cleaned particle stacks and used to train 5 separate Topaz models (Bepler et al., 2019). Each Topaz model was used to pick over all 26,035 micrographs. Picked particles from the original Blob Picker and all 5 Topaz models were then combined, and duplicate particles within 50 Å of one another were removed, yielding a consensus stack of 2,822,907 particles that were extracted in a single job. These particles were subjected to a single round of 2D classification. To maximize particle recovery, only classes lacking CFTR altogether were discarded, and the remaining 2,820,368 were carried forward for further processing.

These particles were then used for *ab initio* reconstruction with 9 classes and a maximum alignment resolution of 8 Å, yielding 4 “junk classes” and the same 5 high-quality reconstructions that were resolved from the blob pick alone. The full particle stack was subjected to 3 rounds of heterogeneous refinement using these initial volumes as bait, yielding the 9 classes shown in **Figure S1**. These volumes were used as bait for all subsequent heterogeneous refinements. Particles contributing to the 5 high-quality classes were subjected to further processing.

Particles contributing to the NBD-narrowly-separated and NBD-widely-separated classes were combined into a single stack and subjected to 3 iterative rounds of heterogeneous refinement. This yielded final stacks of 75,224 (widely-NBD-separated) and 72,146 (narrowly-NBD-separated) particles. Particles contributing to the pre-hydrolytic (O_1_) class were subjected to the same pipeline of heterogeneous refinement, yielding a final stack of 58,410 particles. Final particle stacks were then subjected to non-uniform refinement, reference-based motion correction, CTF refinement, and local refinement to generate the final maps.

To maximize recovery of particles in the C_2_ state, we performed two rounds of 3D variability analysis and 3DVA clustering (Punjani and Fleet, 2021). The first 3DVA was performed with 3 principal modes and visualized in cluster mode with 20 clusters on the stack of 290,440 particles in the NBD-cracked class from the initial heterogeneous refinement. This revealed heterogeneity in both the pore region, particularly in the local conformations of TMs 8 and 12, and in the degree of separation at the degenerate site. As these conformational changes were correlated (i.e., greater degenerate site separation corresponded to TMs 8 and 12 adopting a pore-closed conformation), we combined these particles for further processing, resulting in the C_2_ map. The other clusters were joined into a stack of 251,703 particles for further processing, which produced the post-hydrolytic (O_2_) state.

The second round of 3DVA used the same parameters as the first but was performed on a consensus stack consisting of particles from the NBD-tightly-dimerized, NBD-cracked, and partial classes from the initial rounds of heterogeneous refinement. This yielded additional particles in the C_2_ state, which were combined with those found in the initial 3DVA. Duplicate particles were removed using a more conservative inter-particle distance of 90 Å, resulting in a stack of 80,616 particles in the C_2_ class for further processing. For both the O_2_ and C_2_ stacks, particles were subjected to a round of 1-class *ab initio* reconstruction to verify conformation. Both stacks were then subjected to 3 rounds of heterogeneous refinement.

Because the C_2_ particle stack was found by 3DVA on overlapping stacks, there was a possibility that these particles could be found in both this and other final particle stacks. To ensure the final stacks were independent of one another, we used the Particle Sets job in CryoSPARC to identify particles with intersecting unique identifier (UID) values between the C_2_ and all other final stacks. This was possible due to all final particles originating from a single extraction job. We found minimal overlap, with the greatest shared particle population (6,083 particles) occurring between the C_2_ and O_2_ stacks. To sort these 6,083 particles into the appropriate classes, they were subjected to a round of *ab initio* reconstruction using a maximal resolution of 8 Å. Resulting reconstructions were then examined for similarity to either C_2_ or O_2_ and assigned accordingly. This resulted in final stacks of 35,334 (C_2_) and 81,828 (O_2_) particles. These particles were then subjected to non-uniform refinement, reference-based motion correction, CTF refinement, and local refinement to generate the final maps. 3DVA on the final particle sets confirmed there was no remaining discrete heterogeneity.

FSC curves were generated in CryoSPARC and resolutions were reported based on the 0.143 criterion. To ensure FSC curves reflect the gold-standard, particle stacks were split randomly into half sets using the “Force re-do GS split” command as part of all final non-uniform refinements. Masking and B-factor sharpening were determined automatically in CryoSPARC.

### Model building and refinement

Sharpened and unsharpened maps from local refinement jobs were used for model building. Molecular models were initially built by rigid body fitting existing CFTR structures into the cryo-EM maps. The models used were: dephosphorylated, ATP-bound CFTR (PDB: 8FZQ) (widely- and narrowly-NBD-separated), phosphorylated CFTR (E1371Q) in complex with lumacaftor (VX-809) (7SVD) (O_1_), phosphorylated CFTR (E1371Q/ΔF508) in complex with elexacaftor (VX-445) (8EIG) (C_2_ and O_2_). After initial fitting, models were iteratively edited and refined in Coot, ISOLDE (Croll, 2018), and PHENIX (Adams et al., 2010). The quality of the final models was assessed with MolProbity (Chen et al., 2010). Refinement statistics are summarized in **Table S1**.

### Pore profiling

The pore visualization shown in **Figure 2F**, **Figure 4F**, and **Figure 6A** was carried out with HOLE using a probe the size of a dehydrated chloride ion (radius 1.7 Å) to highlight where the pore becomes impassable to permeant ions (Smart et al., 1996). Quantitative pore profiling of the pre- and post-hydrolytic states in **Figure 4G** was carried out with HOLE using a probe the size of a water molecule (radius 1.4 Å) to ensure continuous sampling throughout the pore’s narrowest regions. The resulting pore radii were then extracted and plotted as a function of length along the pore.

### Figure preparation

Figures were rendered in UCSF ChimeraX (Pettersen et al., 2021). Maps colored by local resolution were generated using CryoSPARC. Structural biology software used in this project was managed by SBGrid (Morin et al., 2013). All figures were prepared in Adobe Illustrator.

## ACKNOWLEDGEMENTS

We thank Rui Yan and Shixin Yang at the Howard Hughes Medical Institute (HHMI) Janelia Cryo-EM facility for support in collecting electron microscopy data; Mark Ebrahim, Johanna Sotiris, and Honkit Ng at Rockefeller’s Evelyn Gruss Lipper Cryo-Electron Microscopy Resource Center for assistance in screening grids. We thank members of the Chen and Mackinnon laboratories for helpful discussions and Dr. Jesper Levring for comments on the manuscript.

## AUTHOR CONTRIBUTIONS

P.G.Y. determined the cryo-EM structures. P.G.Y. and J.C. analyzed the structures and wrote the manuscript.

## DATA AND CODE AVAILABILITY

The cryo-EM maps have been deposited in the Electron Microscopy Data Bank under the accession code EMD-79253 (C_2_), EMD-79285 (O_1_), EMD-79257 (O_2_), EMD-79282 (narrow NBD-separated), EMD-79283 (wide NBD-separated). The corresponding atomic models have been deposited in the Protein Data Bank under accession code 38ZC (C_2_), 39AQ (O_1_), 38ZQ (O_2_), 39AM (narrow NBD-separated), and 39AN (wide NBD-separated).

## SUPPLEMENTARY FIGURES

**Figure S1.**
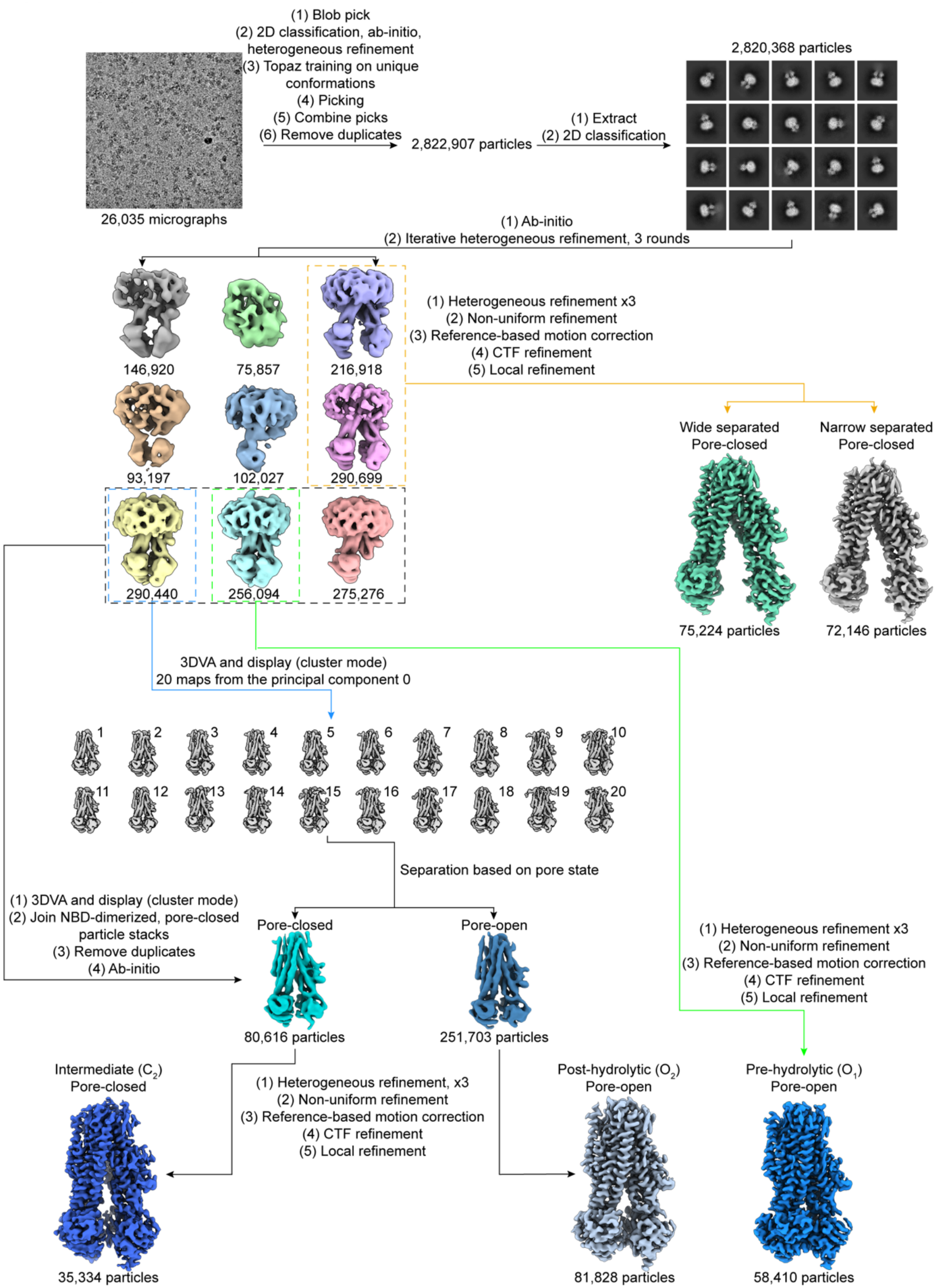
Cryo-EM data processing pipeline. High-quality classes from the initial round of heterogeneous refinement used for further processing are indicated by the dotted boxes. The widely NBD-separated (purple) and narrowly NBD-separated (pink) classes are in the orange box. The tightly NBD-dimerized class (cyan) is indicated by the green box, and the NBD-cracked class (yellow) is indicated by the blue box. The partial class (salmon), tightly NBD-dimerized, and NBD-cracked classes are in the black box to indicate their inclusion in the second-pass 3DVA. Final maps are indicated by larger size and are shown at a contour level of 0.055.

**Table S1.** Cryo-EM data collection, refinement, and validation statistics.

|  | Wide separated<br>(EMDB-79283)<br>(PDB 39AN) | Narrow separated<br>(EMDB-79282)<br>(PDB 39AM) | Intermediate (C<sub>2</sub>)<br>(EMDB-79253)<br>(PDB 38ZC) | Pre-hydrolytic (O<sub>1</sub>)<br>(EMDB-79285)<br>(PDB 39AQ) | Post-hydrolytic (O<sub>2</sub>)<br>(EMDB-79257)<br>(PDB 38ZQ) |
|---|---|---|---|---|---|
| **Data collection and processing** |  |  |  |  |  |
| Magnification | 165,000 | 165,000 | 165,000 | 165,000 | 165,000 |
| Voltage (kV) | 300 | 300 | 300 | 300 | 300 |
| Electron exposure (e–/Å<sup>2</sup>) | 50 | 50 | 50 | 50 | 50 |
| Defocus range (µm) | 0.8–1.5 | 0.8–1.5 | 0.8–1.5 | 0.8–1.5 | 0.8–1.5 |
| Pixel size (Å) | 0.743 | 0.743 | 0.743 | 0.743 | 0.743 |
| Symmetry imposed | C1 | C1 | C1 | C1 | C1 |
| Initial particle images (no.) | 2,822,907 | 2,822,907 | 2,822,907 | 2,822,907 | 2,822,907 |
| Final particle images (no.) | 75,224 | 72,146 | 35,334 | 58,410 | 81,828 |
| Map resolution (Å) | 3.0 | 2.9 | 3.5 | 2.7 | 2.9 |
| FSC threshold | 0.143 | 0.143 | 0.143 | 0.143 | 0.143 |
| **Refinement** |  |  |  |  |  |
| Initial model used (PDB code) | 8FZQ | 8FZQ | 8EIG | 7SVD | 8EIG |
| Model resolution (Å) | 2.9 | 3.0 | 3.4 | 2.7 | 2.9 |
| FSC threshold | 0.143 | 0.143 | 0.143 | 0.143 | 0.143 |
| Map sharpening *B* factor (Å<sup>2</sup>) | 74.0 | 68.5 | 69.9 | 61.6 | 71.1 |
| Model composition |  |  |  |  |  |
| Non-hydrogen atoms | 9229 | 9334 | 9264 | 9513 | 9231 |
| Protein residues | 1153 | 1170 | 1138 | 1173 | 1143 |
| Ligands | 4 | 4 | 8 | 16 | 6 |
| *B* factors (Å<sup>2</sup>) |  |  |  |  |  |
| Protein | 85.38 | 140.83 | 109.27 | 100.13 | 91.79 |
| Ligand | 116.47 | 174.96 | 110.59 | 66.85 | 106.97 |
| R.m.s. deviations |  |  |  |  |  |
| Bond lengths (Å) | 0.004 | 0.003 | 0.004 | 0.004 | 0.004 |
| Bond angles (°) | 0.676 | 0.663 | 0.731 | 0.655 | 0.768 |
| Validation |  |  |  |  |  |
| MolProbity score | 1.31 | 1.35 | 1.61 | 1.20 | 1.45 |
| Clashscore | 5 | 4 | 6 | 3 | 5 |
| Poor rotamers (%) | 0.20 | 0.70 | 0.40 | 0.60 | 0.50 |
| Ramachandran plot |  |  |  |  |  |
| Favored (%) | 97.63 | 97.49 | 95.74 | 97.51 | 96.91 |
| Allowed (%) | 2.37 | 2.51 | 4.26 | 2.49 | 3.09 |
| Disallowed (%) | 0 | 0 | 0 | 0 | 0 |

**Figure S2.**
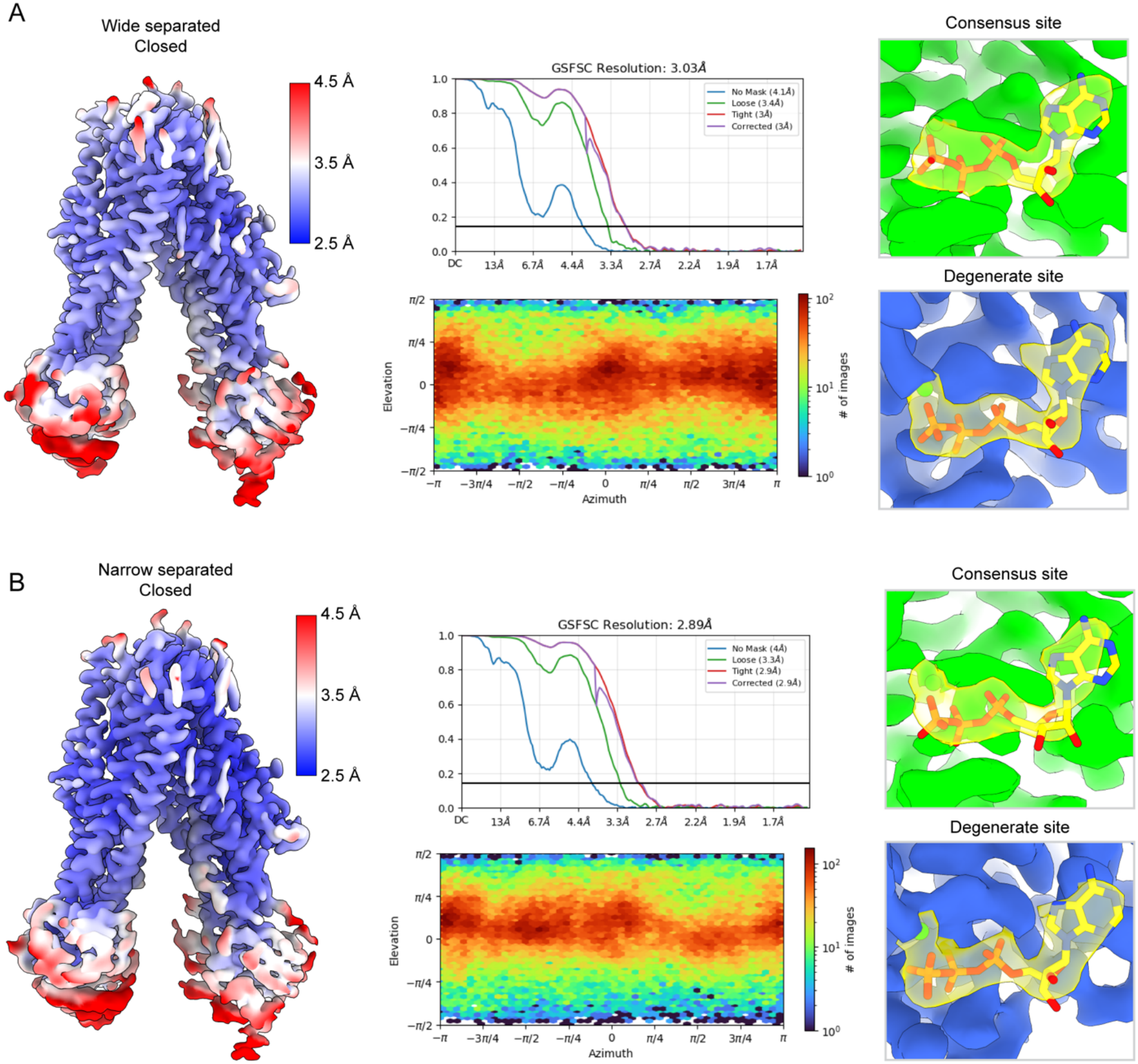
Cryo-EM analysis of NBDs-separated reconstructions and nucleotide density. Local resolution estimation, Fourier shell correlation curve, angular distribution of particles, and nucleotide density for the widely NBD-separated (**A**) and narrowly NBD-separated (**B**) reconstructions. Local resolution maps are shown at 0.05 contour. Nucleotide density is shown at a 0.065 contour.

**Figure S3.**
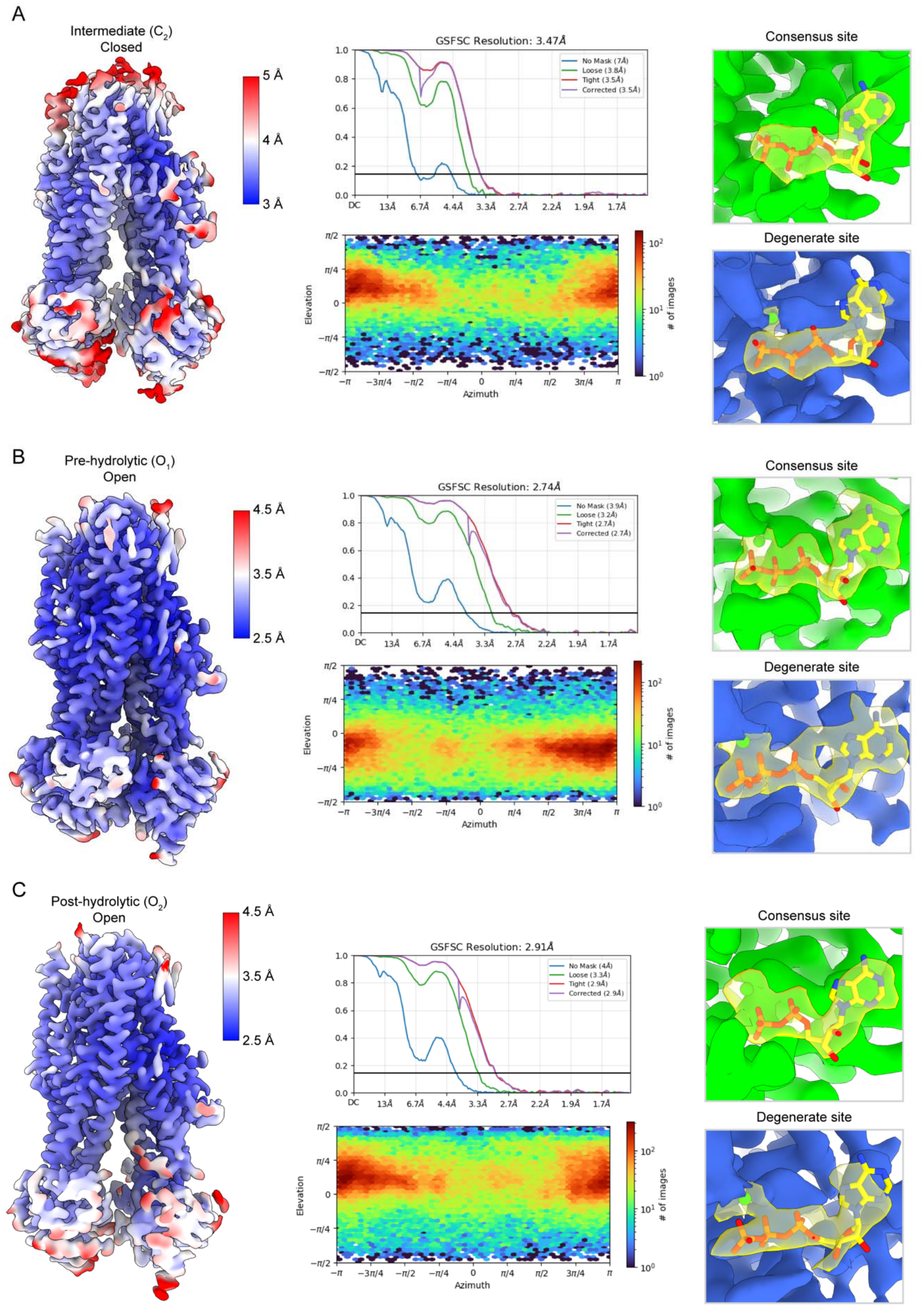
Cryo-EM analysis of dimerized reconstructions and nucleotide density. Local resolution estimation, Fourier shell correlation curve, angular distribution of particles, and nucleotide density for the intermediate (C_2_) (**A**), pre-hydrolytic (O_1_) (**B**), and post-hydrolytic (O_2_) (**C**) reconstructions. Local resolution maps are shown at 0.055 contour. Nucleotide density is shown at a 0.065 contour.

**Figure S4.**
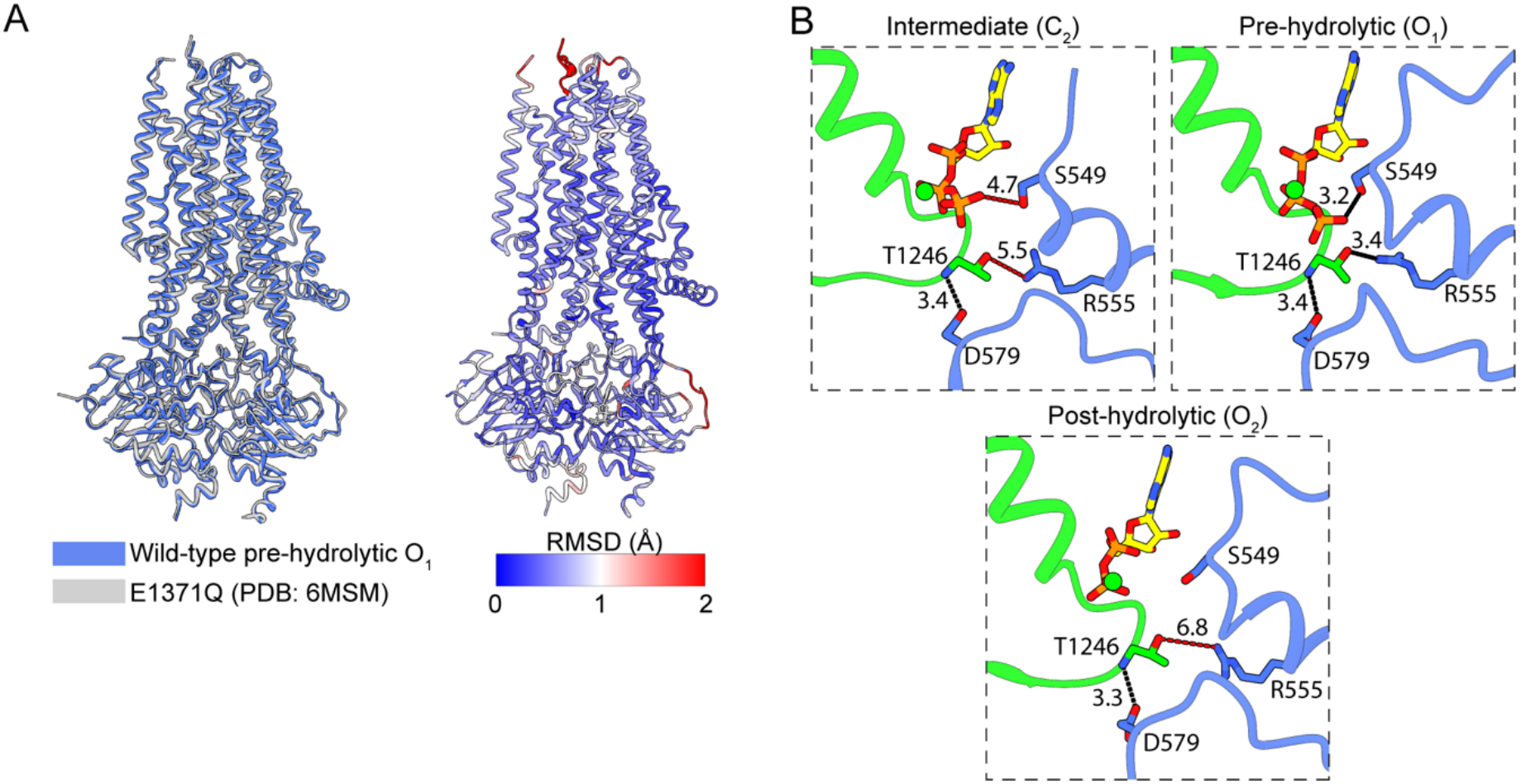
The pre-hydrolytic state of the channel is similar to CFTR (E1371Q) structures. **(A)** (*Left*) Superposition of pre-hydrolytic (O_1_) WT CFTR (blue) with the structure of CFTR (E1371Q) (PDB: 6MSM) (silver). (*Right*) Structure of pre-hydrolytic (O_1_) WT CFTR colored by RMSD from the CFTR (E1371Q) structure. **(B)** H-bonding between the two halves of the consensus site changes throughout the gating cycle. Black dotted lines indicate H-bonds. The red dotted lines indicate contacts present in the O_1_ state but not in the C_2_ and O_2_ states.

**Figure S5.**
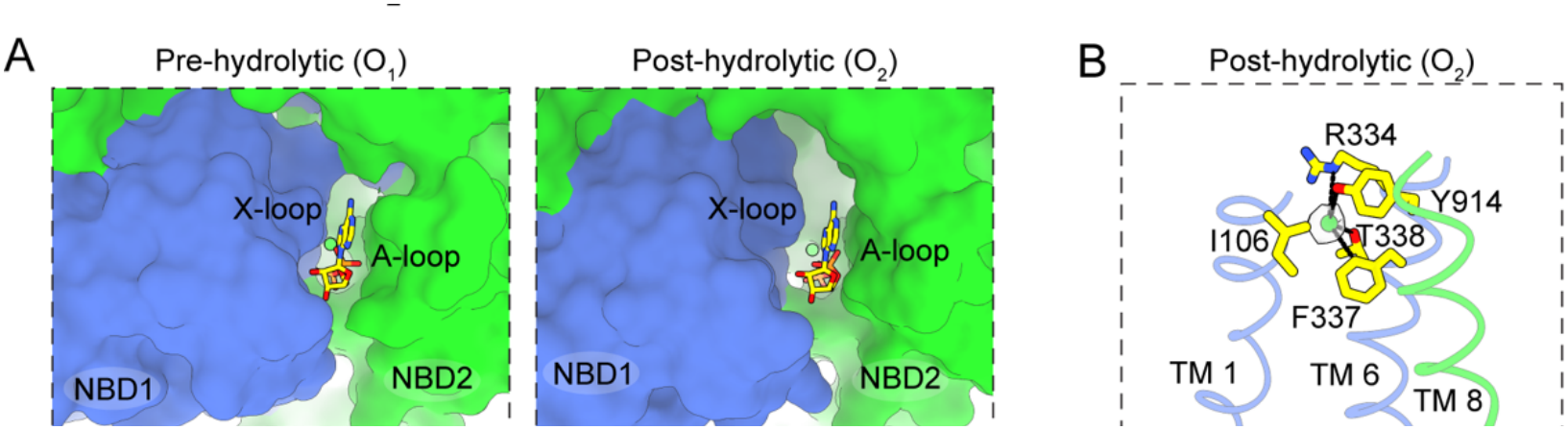
The O_2_ state widens at the consensus site, but the channel remains open. **(A)** Side-by-side comparison of consensus site separation in the O_1_ and O_2_ states. CFTR is shown as surface. The narrowest point between the entrance to the site and the signature motif serine is between the O_γ_ of T547 on the X-loop and C_β_ of Y1219 on the A-loop. In the O_1_ state, this distance is 7.8 Å, and in the O_2_ state, it is 8.1 Å. **(B)** Zoom-in view of the selectivity filter in the post-hydrolytic (O_2_) state. Residues making up the selectivity filter are shown. A bound chloride ion is shown as a green sphere surrounded by cryo-EM density in silver. Density is shown at a contour level of 0.045.

**Figure S6.**
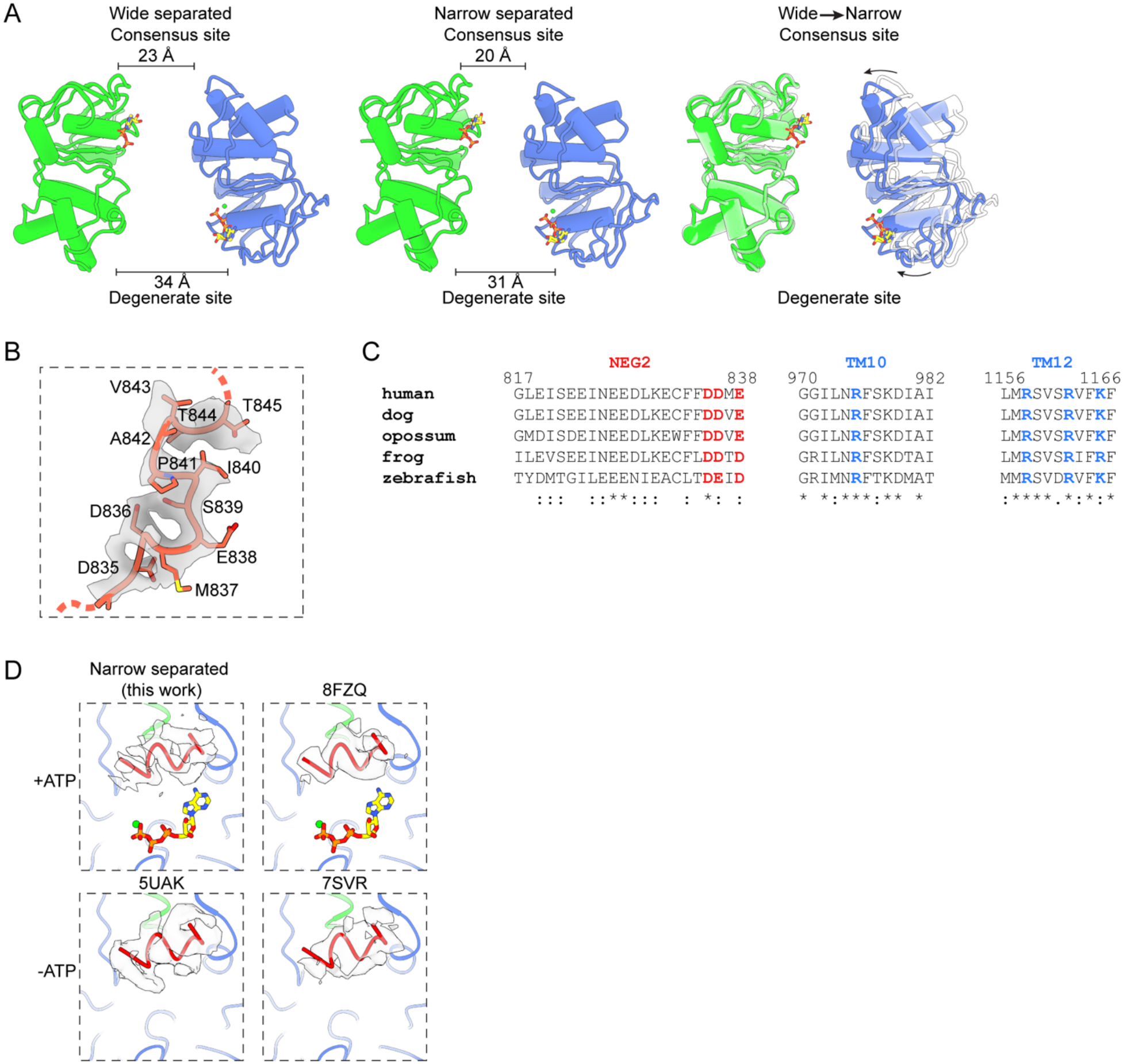
CFTR adopts two distinct NBDs-separated conformations. **(A)** View of the NBDs from the pore in the two NBD-separated states. NBD1 is colored blue, and NBD2 is colored green. Inter-NBD distances are measured from S1347 to G463 at the degenerate site and S549 to G1249 at the consensus site. (*Left*) Widely NBD-separated, (*middle*) narrowly NBD-separated, (*right*) overlay. In the overlay, the widely NBD-separated structure is shown in white. **(B)** The newly resolved NEG2 C-terminus is continuous with residues from the TMD2 elbow helix 2. Density corresponding to the NEG2 C-terminus is shown in silver at a contour level of 0.045. **(C)** Conservation of residues comprising the NEG2-TMD2 interface. CFTR sequences from human, dog, opossum, frog, and zebrafish were retrieved from UniProt using accession numbers P13569, Q5U820, Q2QL74, P26363, Q1LX78, respectively. **(D)** Cryo-EM density in the same position as the NBD1-contacting helical segment is present in the narrowly NBD-separated structure (this work; contour 0.0325) and the structures of dephosphorylated CFTR bound to ATP (PDB: 8FZQ; contour 0.02), dephosphorylated CFTR in the absence of ATP (PDB: 5UAK; contour 1.2), and dephosphorylated CFTR in the absence of ATP and bound to lumacaftor (PDB: 7SVR; contour 0.015). In all panels, the model is the narrowly NBD-separated state, whereas the map corresponds to the indicated reconstruction. Figures were made by aligning maps corresponding to the indicated structures to that of the narrowly NBD-separated structure using the “Fit in map” utility in ChimeraX.

**Figure S7.**
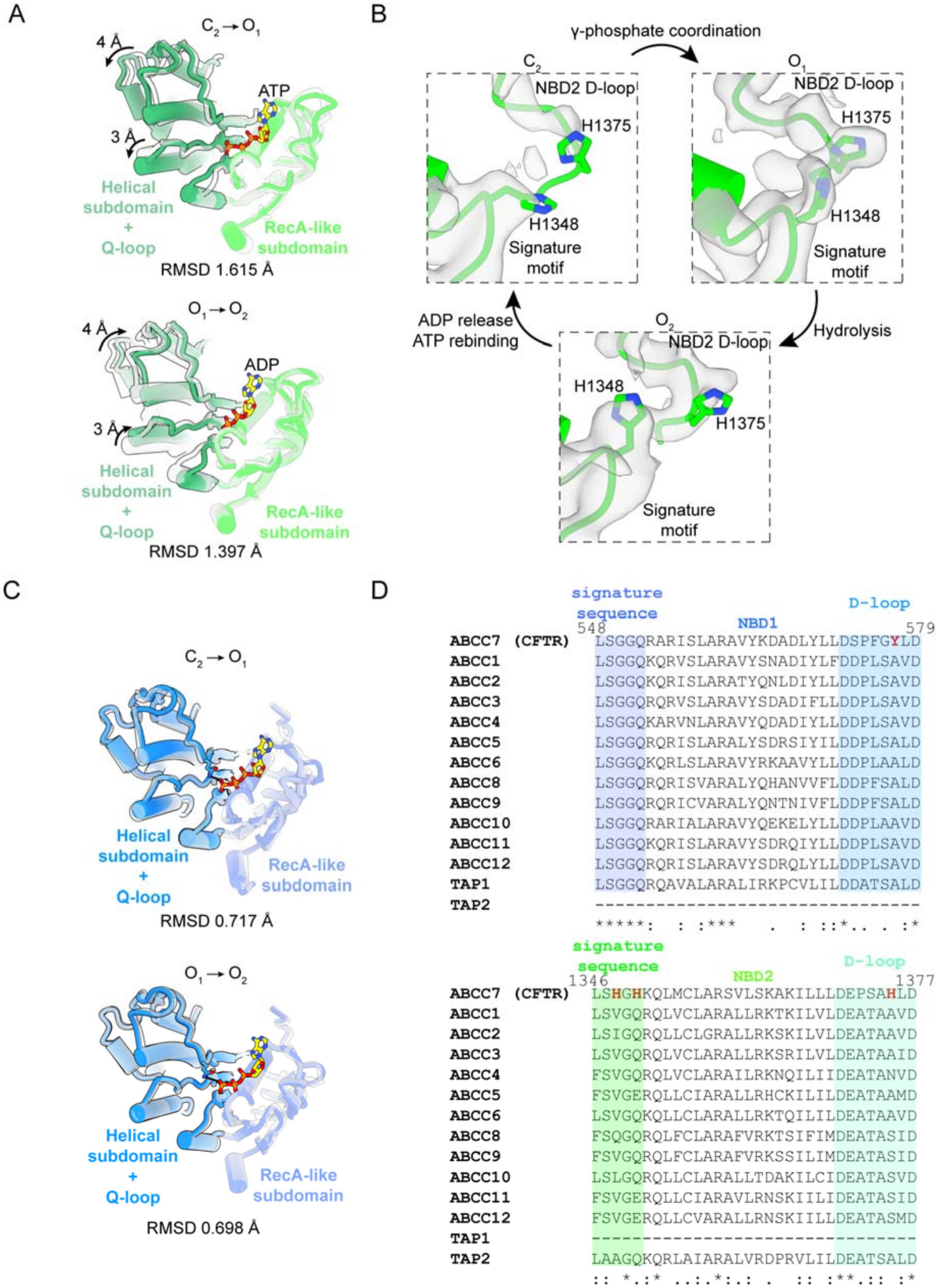
Degenerate site dynamics result from unique aromatics in CFTR D-loops and signature sequence. **(A)** ATP binding at the consensus site stabilizes, whereas hydrolysis loosens NBD2 subdomain association. Superposition of NBD2 at different points in the gating cycle generated by alignment of NBD2 RecA-like domains (residues 1203-1283). In colored models, the RecA-like domain is shown in lime green, the helical subdomain and Q-loop are shown in forest green, and nucleotide is shown as sticks. (*Top*) Stable association of the ATP γ-phosphate drives transition from the C_2_ (gray) to the O_1_ (colored) state by inducing inward rotation of the helical subdomain towards the catalytic core. (*Bottom*) ATP hydrolysis drives transition from the O_1_ to O_2_ via roughly equivalent outward rotation of the helical subdomain. RMSD values reflect the displacement of trimmed C_α_ atoms from only the shown portions of the structure after alignment of the NBD2 RecA-like domains. **(B)** Ordering of the NBD2 signature sequence and D-loop changes throughout the catalytic cycle. Density for H1348 and H1375 is shown superimposed on the molecular model for each of the dimerized reconstructions. Density is shown as silver surface at a contour level of 0.055. **(C)** ATP remains bound at the degenerate site throughout the catalytic cycle, stabilizing NBD1 subdomain association. Superposition of NBD1 at different points in the gating cycle generated by alignment of NBD1 RecA-like domains (residues 391-471). In colored models, the RecA-like domain is shown in dark blue, the helical subdomain and Q-loop are shown in light blue, and nucleotide is shown as sticks. States adjacent to one another in the gating cycle are shown overlaid. (*Top*) C_2_ is shown in gray, and O_1_ is shown in color. (*Bottom*) O_1_ is shown in gray, and O_2_ is shown in color. RMSD values reflect the displacement of trimmed C_α_ atoms from only the shown portions of the structure after alignment of the NBD1 RecA-like domains. **(D)** CFTR contains unique aromatic residues in its NBD2 signature sequence and both D-loops. Sequences from all members of the ABCC subfamily, TAP1, and TAP2 were retrieved from UniProt using accession codes P13569 (CFTR), P33527 (ABCC1), Q92887 (ABCC2), O15438 (ABCC3), O15439 (ABCC4), O15440 (ABCC5), O95255 (ABCC6), Q09428 (ABCC8), O60706 (ABCC9), Q5T3U5 (ABCC10), Q96J66 (ABCC11), Q96J65 (ABCC12), Q03518 (TAP1), Q03519 (TAP2). Signature sequences and D-loops are indicated. Unique aromatic residues found only in CFTR are colored red.

